# Toward Adaptive and Sustainable Shrimp Farming: A Pilot Climate-Informed Monitoring Framework Linking Meteorological Variables, Water Quality, and *Litopenaeus vannamei* Performance in Mediterranean Wetlands

**DOI:** 10.64898/2026.12.04.771349

**Authors:** Eman M. Ismail, Merna Hazem Elsawaf, Hisham A. Abdelrahman, Sherif Sadek, Manal M. Zaki

## Abstract

Climate variability is a growing risk for coastal shrimp farming, yet few farm-level tools make use of routine weather data. This pilot study evaluated a three-tier climate-informed monitoring framework linking weather, pond water quality, and whiteleg shrimp (*Litopenaeus vannamei*) production on a commercial farm in the Dibah Triangle Zone, Egypt. Six semi-intensive ponds supplied from Lake Manzala or the Mediterranean Sea were monitored every two weeks in 2024, alongside daily weather records and FAO-56 reference evapotranspiration (ET₀). No rain fell, and maximum air temperature reached at least 35 °C on 95 of the 122 days from June to September. Pond salinity was 44–55 ppt, and dissolved oxygen (DO) was below 4 mg L⁻¹ in 79% of pond-months. Pond temperature followed air temperature of the previous 14 days (0.29 °C per °C; *p* < 0.001), whereas salinity depended mainly on inflow salinity. Specific growth rate fell as ET₀ rose after adjusting for body size (*p* = 0.043), although ET₀ and size were strongly collinear. Within months, ponds with higher biomass gain had lower salinity and chlorophyll *a*. Routine weather data, particularly air temperature and ET₀, may provide low-cost early-warning inputs, but validation across farms and production cycles is required.

## 1. Introduction

Weather variability is becoming an important, but still poorly quantified, driver of pond water quality (WQ) and production in coastal shrimp farming. Environmental stress affects cultured shrimp mainly by limiting oxygen supply, disturbing osmotic balance and metabolism, and weakening immune function, which raises the risk of disease and production loss. Coastal and deltaic farms are especially exposed because their ponds respond quickly to atmospheric forcing [1–5]. Temperature variability, evaporation, and water balance are now recognized as key constraints on the stability and sustainability of aquaculture production [6,7]. Rising temperatures, shifting wind patterns, and sea level rise (SLR) also alter pond hydrodynamics and WQ, increasing the likelihood of physiological stress and lower production efficiency [3,5].

Egypt’s Nile Delta is among the world’s leading aquaculture regions, yet it is highly vulnerable to climate-related stressors such as salinity intrusion, water scarcity, and ecosystem instability [8–10]. In the Dibah Triangle Zone (DTZ), production reached about 123,000 tonnes from 15,453 ha (≈8 t ha⁻¹) in 2022 [11,12]. At this level of intensification, the carrying capacity of the system is increasingly exceeded, leading to nutrient accumulation, oxygen depletion, and reduced environmental resilience. The DTZ belongs to a Mediterranean coastal wetland system connected to Lake Manzala and the Mediterranean Sea, where strong hydrological connectivity and variable salinity directly shape the physicochemical conditions of farm ponds [13–15]. Long-term observations show growing WQ variability under combined climatic and human pressures, with measurable effects on aquatic health and productivity [9,15–18].

In this setting, whiteleg shrimp (*Litopenaeus vannamei*) farming has expanded rapidly because of the species’ efficient feed conversion and fast growth [19–21]. Although *L. vannamei* tolerates a wide range of conditions, its performance remains tightly bound to WQ thresholds, particularly for temperature, dissolved oxygen (DO), pH, and salinity [22,23]. Intensification raises short-term output but also makes ponds more sensitive to environmental disturbance; without adaptive management, the result can be metabolic stress, poor growth, immunosuppression, and disease outbreaks [8,24,25].

Air temperature, humidity, wind speed, and solar radiation govern evaporation, oxygen solubility, and nutrient cycling, and therefore much of the stress experienced in culture ponds [26–28]. Biometeorological approaches that turn weather records into indicators of animal stress are already used to guide management in livestock production [29], but they are rarely applied to aquaculture ponds. Reference evapotranspiration (ET₀) summarizes these effects in a single measure of atmospheric evaporative demand and has been linked to water balance, salinity, and nutrient concentration in aquaculture systems [6,27,30]. Because it combines temperature, radiation, humidity, and wind speed, ET₀ is a strong candidate for an operational indicator of pond stress [31–33]. Climate-informed decision-support tools and early-warning systems for aquaculture have attracted growing interest [7,34–36], but most remain conceptual or regional, and few have been tested under commercial pond conditions. As a result, routine weather information is rarely built into farm-level management, and stress is usually detected only after it shows up as poor WQ, disease, or lost production.

Building the climate resilience of coastal aquaculture is also part of the 2030 Agenda for Sustainable Development [37]. Farm-level adaptation in shrimp farming contributes to SDG 2 (sustainable and resilient food production, target 2.4), SDG 6 (water-use efficiency and protection of water-related ecosystems, targets 6.4 and 6.6), SDG 13 (adaptive capacity to climate-related hazards, target 13.1), and SDG 14 (reducing land-based pollution of coastal waters, target 14.1). Yet small and medium shrimp farms in the Nile Delta still lack simple, low-cost tools that turn available weather information into timely decisions on aeration, feeding, and water exchange. Testing such tools at pilot scale under commercial conditions is a necessary step before wider application.

Although considerable effort has been devoted to understanding the impacts of climate change on aquaculture at regional and national scales, relatively little attention has been given to operational indicators that farmers can use in day-to-day management. Bridging the gap between climate information and farm-level decision making remains one of the main challenges in climate adaptation for aquaculture. Consequently, there is growing interest in practical monitoring frameworks capable of translating environmental signals into timely management responses.

To our knowledge, this pilot study is among the first farm-scale assessments in Egypt’s Mediterranean deltaic aquaculture to link weather, pond WQ, and shrimp production under commercial conditions. We propose a three-tier framework (atmospheric forcing, pond response, and production outcome) built from data that most farms already collect or can obtain for free, and we used it to test three working hypotheses: (i) pond temperature and salinity track recent weather; (ii) shrimp grow more slowly under high evaporative demand once body size is taken into account; and (iii) differences in WQ among ponds explain part of the variation in production beyond the shared seasonal pattern.

## 2. Materials and Methods

### 2.1. Pilot Framework Design

The study was designed as a pilot, proof of concept application of a three-tier climate-informed monitoring framework. Tier 1 (atmospheric forcing) consisted of daily station and satellite weather variables and FAO-56 ET₀; Tier 2 (pond response) consisted of WQ measured in the ponds and in their inflow water; and Tier 3 (production outcome) consisted of shrimp growth, biomass gain, and harvest performance. The tiers were linked at three time scales: individual sampling dates, the intervals between growth samplings, and calendar months. The pilot was confined to one commercial farm, so all six ponds shared the same weather and the same management team. The ponds were, however, supplied from two different sources (three ponds each), which allowed a first look at how inflow water modifies the response of ponds to weather. The framework was judged against three criteria: (i) whether it could run on routinely available farm and weather data; (ii) which weather and WQ variables were associated with pond conditions and production after accounting for the seasonal trend; and (iii) what data and analytical steps would be needed to scale it up to multiple farms and seasons. The framework was conceived as a scalable decision-support approach rather than a site-specific predictive model. Accordingly, the objective was not to establish causality but to identify operational indicators potentially useful for adaptive farm management under variable climatic conditions.

### 2.2. Study Design and Environmental Context

A prospective observational field study was carried out during the 2024 production season (May–December; day of year (DOY) 137–366) on a private shrimp farm in the DTZ near Port Said, Egypt (31°21′53″ N, 32°03′16″ E; 31.3647° N, 32.0544° E). The DTZ is part of a Mediterranean coastal wetland associated with Lake Manzala, with intermittent exchange of brackish and marine water with the Mediterranean Sea. This low-lying area has strong hydrological connectivity, variable salinity, and a marked response to seasonal weather. The climate is semi-arid Mediterranean, with hot, dry summers and mild winters. The farm has two inflow sources, brackish water from Lake Manzala and seawater from the Mediterranean, and has little access to fresh water. Daily weather records were combined with WQ, growth, and production data collected every two weeks during routine pond monitoring. The farm lies approximately 0.37 m above mean sea level according to MERRA-2 reanalysis data [38]. Pond water-quality and harvest records from this production cycle were partly reported in an earlier comparison of the two inflow sources [17]. Here they are used only as the pond-level layer of the framework; the daily weather records, FAO-56 ET₀, and the interval and within-month analyses linking weather to pond conditions and growth are new to this study.

### 2.3. Farm Management and Production System

The farm consists of eight earthen ponds covering approximately 9.7 ha (24 acres), with sandy-clay to sandy-clay loam soils and a water depth of 1.25–1.5 m. Six semi-intensive grow-out ponds (0.54–1.16 ha; 4.95 ha in total) were monitored. Ponds A, B, and C were supplied from Lake Manzala and ponds D, E, and F from the Mediterranean Sea. Post-larvae (0.005–0.022 g) from a commercial hatchery in Damietta Governorate were stocked between 16 May and 3 June 2024 at densities ranging from 8.2 to 18.5 PL m^-2^. Shrimp were fed a commercial pelleted diet containing 30% crude protein (Grand Aqua, Cairo, Egypt). The same feed formulation was used throughout the production cycle, with feed particle size adjusted according to shrimp growth stage following routine farm practice. Each pond was equipped with 8-HP paddlewheel aerators. Water exchange, aeration schedules, and feeding adjustments were implemented by farm personnel according to routine farm protocols and observed pond conditions. Detailed daily records of management interventions, including feed particle size, water-exchange volumes, and operational adjustments, were not available and therefore could not be incorporated into the analyses. Each pond was harvested once, between 25 September and 6 December 2024, after 131–202 days of culture. Survival was calculated at harvest as the number of shrimps harvested relative to the number stocked, with harvest numbers estimated from total harvest biomass and mean final body weight. Farm layout, hydrological setting, and key management practices are summarized in Table 1.

**Table 1.** Spatial, environmental, and operational context of the study farm in the Dibah Triangle Zone (DTZ), Port Said, Egypt. Farm details were partly reported previously [17].

| **Item** | **Description** |
|---|---|
| **Farm location and topography** | Dibah Triangle, Port Said, Egypt (approx. 31.36° N, 32.05° E), situated within a low-elevation coastal flat Mediterranean deltaic topography with sandy-clay to sandy-clay loam soils. |
| **Hydrological setting** | Water inputs from Lake Manzala (brackish) and the Mediterranean Sea (saline), as well as effluent from DTZ's marine aquaculture farms, are all subject to tidal forcing and seasonal variability. |
| **Environmental perspective** | High sensitivity to salinity fluctuations, evaporative stress, and episodic flooding associated with tidal fluctuations and sea-level variability. |
| **Anthropogenic stress** | Surrounding aquaculture activities and agricultural drainage contribute to nutrient loading and variability in water quality. |
| **Aquaculture system** | Semi-intensive production in six earthen ponds (0.54–1.16 ha); ponds A–C supplied from Lake Manzala and D–F from the Mediterranean Sea. |
| **Post-larvae (PL) source** | Commercial shrimp hatchery in Damietta governorate, Egypt. |
| **Stocking density** | Pond-specific stocking densities ranged from 8.2 to 18.5 PL m<sup>−2</sup> |
| **Feeding regime** | Commercial pelleted feed (30% crude protein; Grand Aqua, Cairo, Egypt); feeding managed according to routine farm practice. |
| **Aeration system** | Paddlewheel aerators (8 HP each); operation followed routine farm management procedures. |
| **Monitoring scheme** | Every two weeks: temperature, salinity, and pH in ponds and inflows, and DO in ponds; TAN, nitrite, phosphate, iron, chlorophyll a, alkalinity, and hardness on nine dates. |
| **Shrimp sampling** | About every two weeks by cast net; about 30 shrimp per pond weighed individually |
| **Harvesting strategy** | Single terminal harvest per pond at production cycle's end. |
| **Harvest dates** | Lake Manzala ponds: 5-6 December 2024 (DOY 340-341); Mediterranean ponds: 25 September-19 October 2024 (DOY 269-293). |

### 2.4. Meteorological Assessment

Weather data were collected to describe seasonal atmospheric forcing over the 2024 cycle and to calculate ET₀. Daily variables included air temperature (maximum, minimum, and mean; °C), relative humidity (RH; %), dew point temperature (°C), precipitation (mm day⁻¹), sea level pressure (SLP; kPa), wind speed (m s⁻¹) and direction (°), and solar radiation (MJ m^-2^ day⁻¹). Together these describe the thermal, radiative, and air-movement conditions that control evaporation, gas exchange, and water balance in coastal ponds. Precipitation was recorded to assess dilution potential, but it remained zero throughout the study period.

Two complementary sources were used to improve coverage and continuity under data-limited coastal conditions. Air temperature, relative humidity, dew point, sea level pressure, and wind speed (converted from the 10 m station height to 2 m with FAO-56 Equation 47) came from the Port Said International Airport–El Gamil station (ICAO: HEPS; WMO ID 62337) [39]; solar radiation and wind direction were taken from the NASA POWER project for the DTZ grid cell (31.3647° N, 32.0544° E) [38]. Two HEPS records were clearly erroneous (28 December, with identical values of 28.0 for temperature, humidity, and dew point; and a sea level pressure of 92.09 kPa on 7 December) and were treated as missing. ET₀ was calculated with the FAO-56 Penman–Monteith equation (Equation (1)), which combines net radiation, air temperature, humidity, and wind speed into one measure of evaporative demand [40,41]:

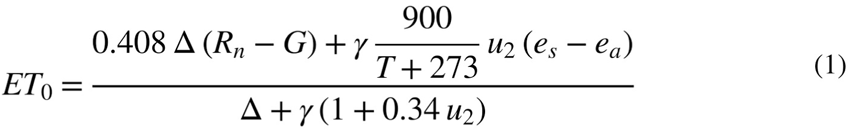

where ET₀ is daily reference evapotranspiration (mm day⁻¹); Δ is the slope of the saturation vapor pressure curve (kPa °C⁻¹); Rₙ is net radiation (MJ m^-2^ day⁻¹); G is soil heat flux (taken as zero at the daily scale); γ is the psychrometric constant (kPa °C⁻¹); T is mean daily air temperature (°C); u₂ is wind speed at 2 m height (m s⁻¹); and (eₛ − eₐ) is the vapor pressure deficit (kPa), derived from air and dew point temperatures. Intermediate calculations followed the FAO-56 protocol [40]. Net radiation was calculated as Rₙ = 0.77 Rₛ − Rₙₗ, where Rₛ is NASA POWER solar radiation and Rₙₗ is net longwave radiation from daily maximum and minimum temperature, actual vapor pressure, and the ratio of Rₛ to clear-sky radiation (FAO-56 Equations 37–39).

Daily values were summarized by month for description (Tables 2 and 3; Figure 1). For analysis, they were also averaged over the 14 days up to and including each WQ sampling date and over each interval between growth samplings. Heat exposure was summarized for June–September as the number of days with maximum air temperature ≥ 35 °C. Precipitation was zero throughout and was not analyzed.

**Figure 1.**
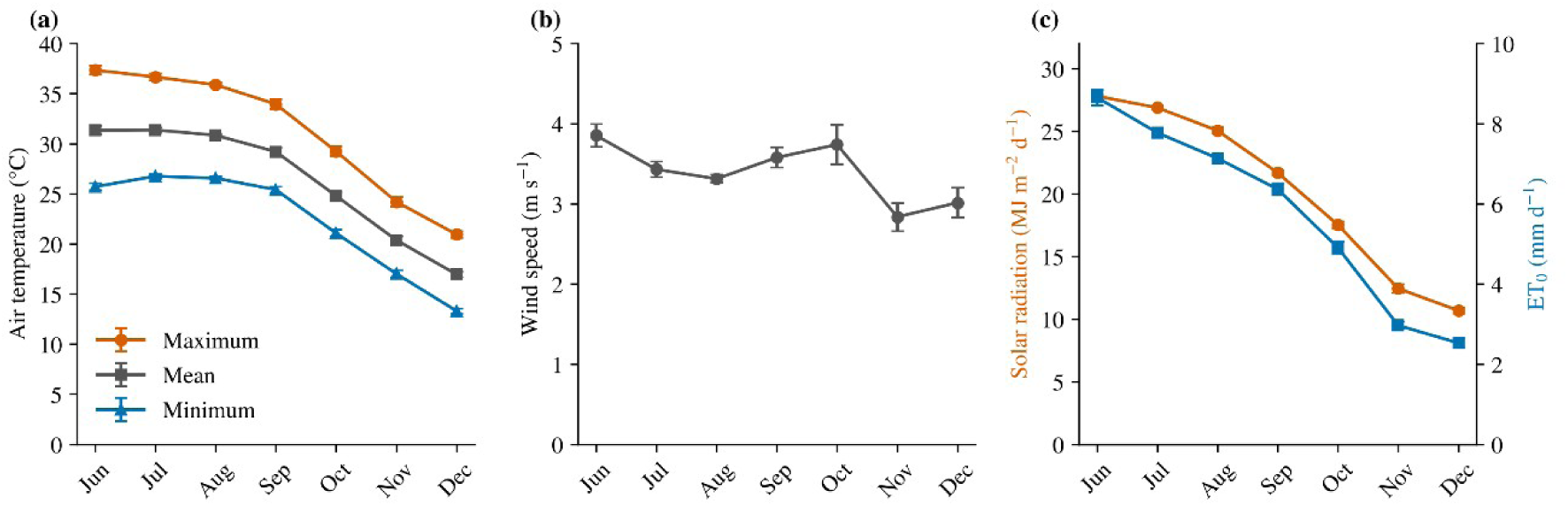
Monthly weather during the 2024 production season in the Dibah Triangle Zone (DTZ), Port Said, Egypt: (a) maximum, mean, and minimum air temperature; (b) wind speed; (c) solar radiation and reference evapotranspiration (ET₀). Values are monthly means ± *SE* of daily records (HEPS station and NASA POWER). ET₀ was calculated with FAO-56 using net radiation and 2 m wind speed.

**Table 2.** Descriptive statistics of daily weather variables during the 2024 production season (June– December), DTZ, Port Said.

| **Variable** | **mean ± *SE*** | **min–max** |
|---|---|---|
| **Air temperature (°C)** | 26.44 ± 0.39 | 13.70–37.80 |
| **RH (%)** | 53.47 ± 0.64 | 19.90–84.20 |
| **Dew point (°C)** | 15.24 ± 0.33 | −2.40–22.20 |
| **Wind speed (m s<sup>−1</sup>)** | 3.40 ± 0.06 | 1.22–7.19 |
| **SLP (kPa)** | 99.84 ± 0.04 | 98.48–101.08 |
| **Solar radiation (MJ m<sup>−2</sup> day<sup>−1</sup>)** | 20.28 ± 0.45 | 7.64–29.60 |
| **Wind direction (°)** | 249.81 ± 8.51 | 1.40–359.50 |
| **Precipitation (mm day<sup>−1</sup>)** | 0.00 ± 0.00 | 0.00–0.00 |
| **ET<sub>0</sub> (mm day<sup>−1</sup>)** | 5.77 ± 0.16 | 1.67–11.62 |

Values are mean ± standard error (*SE*) of daily records. Data sources: HEPS station (WMO ID 62337) for air temperature, relative humidity (RH), dew point, wind speed (10 m station height), and sea level pressure (SLP); NASA POWER for solar radiation and wind direction. ET<sub>0</sub> was calculated with the FAO-56 Penman–Monteith equation using net radiation and wind speed converted to 2 m. Two erroneous HEPS records (28 December; SLP on 7 December) were treated as missing.

**Table 3.** Monthly weather statistics in the DTZ, Port Said, during the 2024 production season (June–December).

| **Variable** | **June** |  | **July** |  | **August** |  |  |  |
|  | **mean ± *SE*** | **min–max** | **mean ± *SE*** | **min–max** | **mean ± *SE*** | **min–max** |  |  |
|---|---|---|---|---|---|---|---|---|
| **Air temperature (°C)** | 31.33 ± 0.39 | 28.90–37.80 | 31.36 ± 0.25 | 29.00–34.40 | 30.84 ± 0.11 | 29.50–32.50 |  |  |
| **RH (%)** | 43.26 ± 1.77 | 19.90–55.50 | 52.32 ± 1.20 | 37.30–60.10 | 54.63 ± 0.70 | 45.60–60.20 |  |  |
| **Dew point (°C)** | 15.82 ± 0.59 | 5.10–19.70 | 19.32 ± 0.30 | 14.60–22.20 | 19.68 ± 0.24 | 16.40–21.70 |  |  |
| **Wind speed (m s<sup>-1</sup>)** | 3.85 ± 0.14 | 2.86–5.72 | 3.43 ± 0.10 | 2.42–4.53 | 3.31 ± 0.05 | 2.81–3.75 |  |  |
| **SLP (kPa)** | 99.46 ± 0.04 | 99.05–100.17 | 99.24 ± 0.02 | 98.88–99.48 | 99.45 ± 0.03 | 99.14–99.84 |  |  |
| **Solar radiation (MJ m<sup>-2</sup> day<sup>-1</sup>)** | 27.79 ± 0.16 | 25.79–29.60 | 26.87 ± 0.15 | 25.00–28.74 | 25.04 ± 0.26 | 20.65–27.34 |  |  |
| **Wind direction (°)** | 285.31 ± 18.62 | 3.50–353.20 | 297.02 ± 14.26 | 2.90–350.20 | 321.00 ± 1.91 | 300.70–344.30 |  |  |
| **Precipitation (mm day<sup>-1</sup>)** | 0.00 ± 0.00 | 0.00–0.00 | 0.00 ± 0.00 | 0.00–0.00 | 0.00 ± 0.00 | 0.00–0.00 |  |  |
| **ET<sub>0</sub> (mm day<sup>-1</sup>)** | 8.65 ± 0.20 | 7.30–11.62 | 7.77 ± 0.11 | 7.12–10.19 | 7.13 ± 0.07 | 6.12–7.73 |  |  |
| **Variable** | **September** |  | **October** |  | **November** |  | **December** |  |
|  | **mean ± *SE*** | **min–max** | **mean ± *SE*** | **min–max** | **mean ± *SE*** | **min–max** | **mean ± *SE*** | **min–max** |
| **Air temperature (°C)** | 29.19 ± 0.37 | 26.50–33.80 | 24.79 ± 0.35 | 21.00–28.30 | 20.37 ± 0.37 | 15.30–22.70 | 16.95 ± 0.26 | 13.70–18.90 |
| **RH (%)** | 52.70 ± 1.53 | 28.40–65.20 | 54.56 ± 1.13 | 37.00–64.00 | 58.73 ± 1.43 | 43.70–72.50 | 58.03 ± 2.20 | 32.40–84.20 |
| **Dew point (°C)** | 17.65 ± 0.38 | 12.20–21.30 | 14.35 ± 0.60 | 4.60–19.20 | 11.58 ± 0.54 | 5.30–17.10 | 7.99 ± 0.69 | −2.40 –14.70 |
| **Wind speed (m s<sup>-1</sup>)** | 3.58 ± 0.13 | 2.22–5.31 | 3.74 ± 0.25 | 1.67–7.19 | 2.84 ± 0.18 | 1.33–4.72 | 3.01 ± 0.18 | 1.22–5.08 |
| **SLP (kPa)** | 99.76 ± 0.03 | 99.5–100.07 | 100.09 ± 0.04 | 99.70–100.54 | 100.36 ± 0.08 | 98.48–100.85 | 100.58 ± 0.06 | 98.48–101.08 |
| **Solar radiation (MJ m<sup>-2</sup> day<sup>-1</sup>)** | 21.67 ± 0.22 | 19.17–23.25 | 17.51 ± 0.28 | 14.80–20.35 | 12.43 ± 0.33 | 8.50–14.69 | 10.69 ± 0.22 | 7.64–12.16 |
| **Wind direction (°)** | 242.17 ± 25.12 | 3.90–353.40 | 176.33 ± 28.62 | 4.50–358.70 | 225.47 ± 25.30 | 1.40–359.50 | 201.48 ± 21.11 | 23.80–356.30 |
| **Precipitation rate (mm)** | 0.00 ± 0.00 | 0.00–0.00 | 0.00 ± 0.00 | 0.00–0.00 | 0.00 ± 0.00 | 0.00–0.00 | 0.00 ± 0.00 | 0.00–0.00 |
| **ET<sub>0</sub> (mm day<sup>-1</sup>)** | 6.36 ± 0.14 | 5.04–8.37 | 4.90 ± 0.15 | 2.68–6.45 | 2.96 ± 0.09 | 1.77–3.53 | 2.53 ± 0.11 | 1.67–4.42 |

Values are mean ± standard error (*SE*) of daily records. Data sources: HEPS station (WMO ID 62337) for air temperature, relative humidity (RH), dew point, wind speed (10 m station height), and sea level pressure (SLP); NASA POWER for solar radiation and wind direction. ET<sub>0</sub> was calculated with the FAO-56 Penman–Monteith equation using net radiation and wind speed converted to 2 m. Two erroneous HEPS records (28 December; SLP on 7 December) were treated as missing.

### 2.5. Water Quality Monitoring

Pond and inflow water were sampled every two weeks from May to November, following the farm’s routine procedures described previously [17]. Water temperature (°C), salinity (ppt), and pH were measured at each sampling in all six ponds and in both inflow channels; temperature and salinity were recorded to the nearest whole unit. Dissolved oxygen (DO; mg L⁻¹) was measured in situ with a calibrated portable meter (DO 5510, Lutron Electronics, Taipei, Taiwan) and summarized as monthly means per pond. DO was recorded within the same monitoring program but was not reported in [17]. Because DO exhibits strong diel variation, efforts were made to maintain a consistent sampling window throughout the study. Total ammonia nitrogen (TAN), nitrite (NO₂⁻), phosphate (PO₄^3^⁻), total iron, chlorophyll *a*, total alkalinity, and total hardness were analyzed on nine dates between 12 June and 21

October. Negative instrument readings were treated as below detection. Nitrate was not measured. Only samples taken between 1 June and each pond’s harvest date were analyzed, giving 68 pond samples for temperature, salinity, and pH on 13 dates. For each pond sample, the salinity excess was calculated as pond salinity minus the salinity of its inflow water on the same date. Monthly pond means (June– September; 24 pond-months) were used to relate WQ to growth and production.

### 2.6. Shrimp Growth and Production Performance

Approximately 30 shrimp per pond were collected every two weeks using a cast net and weighed individually (g). The sampling procedure was identical among ponds and dates to minimize observer-related variation and allow comparison through time. Monthly indices were calculated with standard Equations (2-5) [19,42], as applied previously in the same area [17]. In addition, average daily gain (ADG; g day⁻¹) and specific growth rate (SGR; % day⁻¹) were calculated for each interval between two successive samplings.

Mean body weight (g):

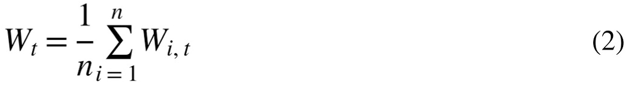

Monthly weight gain (g):

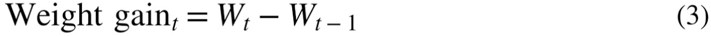

Specific growth rate (SGR, % day⁻¹):

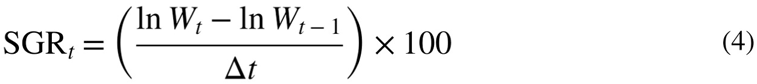

Biomass gain per unit area (kg ha⁻¹):

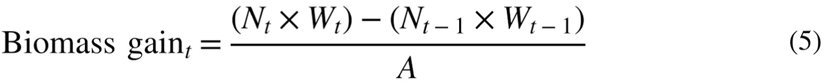

where W_i,t_ is the weight of shrimp *i* at month *t*, *n* is the number of shrimp weighed, W_t_ and W_t−1_ are the mean body weights in successive months, Δt is the number of culture days in the month, N_t_ and N_t−1_ are the estimated numbers of shrimp in successive months, and A is pond area (ha). For June, the mean stocking weight of post-larvae was used as the previous weight. Because survival was only known at harvest, N was set to the number stocked multiplied by that pond’s survival at harvest for every month. Monthly biomass gain is therefore weight gain scaled by a fixed number of shrimp per pond, and it reflects stocking density and survival as well as growth.

Inferential analyses of growth were limited to June–September 2024, when all ponds were still in culture. The interval between 27 and 31 August (four days) showed implausibly large gains in four ponds (0.7–0.9 g day⁻¹) and was excluded from the interval analysis; monthly values were not affected. Harvest performance (survival, final weight, yield, culture length, and weekly weight gain) was recorded for each pond. Full growth and production data are given in File S2.

### 2.7. Statistical Analysis

Analyses were run at three levels. (1) Pond × sampling date: water temperature was related to the mean air temperature of the 14 days up to and including the sampling date, and pond salinity to inflow salinity and the mean ET₀ of the same 14 days, using linear mixed-effects models with pond as a random intercept. (2) Growth intervals: ADG and SGR were related to the mean ET₀ or air temperature of each interval, with the natural logarithm of mean body weight as a covariate and pond as a random intercept (42 intervals). (3) Pond × month (24 pond-months): differences in monthly weight gain and biomass gain among months and ponds were tested with two-way ANOVA (month and pond as factors), and the effect of inflow source was tested in a mixed model with month as a fixed effect and pond as a random intercept. Because WQ, weather, and growth all changed through the season, correlations between monthly WQ and production were calculated after subtracting each month’s mean from every variable (within-month Pearson correlation), so that they describe differences among ponds rather than the shared seasonal trend. Each correlation used only the pond-months with data, and the actual n is reported. Nitrite was not included because it was below detection in most samples. Harvest data (*n* = 6 ponds) were summarized descriptively. Significance was set at *p* < 0.05. Analyses were carried out in Python 3.13 with statsmodels 0.15 (mixed models fitted by restricted maximum likelihood) and SciPy 1.18; the data and outputs are provided in File S2.

## 3. Results

### 3.1. Site Characteristics and Farm Management

The farm lies in the DTZ, Port Said, a Mediterranean deltaic area that is highly sensitive to tidal forcing, salinity variability, and sea level change (Table 1). Its two inflow sources differed in salinity: Lake Manzala water averaged 42.3 ppt and Mediterranean water 46.6 ppt between June and harvest (Table 4). These means differ slightly from those reported in [17] (41.1 and 44.2 ppt) because the present analysis covers only the growing phase, not the whole production cycle. The six ponds also differed in management. Stocking density ranged from 8.2 to 18.5 PL m^-2^, and the Lake Manzala ponds were kept in culture longer (186–202 days; harvested 5–6 December) than the Mediterranean ponds (131–156 days; harvested 25 September–19 October).

**Table 4.** Pond water quality by inflow source from June to harvest, 2024. The underlying measurements were partly reported, over the whole season, in [17].

| **Variable** | **Lake Manzala ponds (A–C)** | **Mediterranean ponds (D–F)** | ***n*** |
|---|---|---|---|
| **Water temperature (°C)** | 30.4 ± 0.2 (28.0–33.0) | 30.9 ± 0.2 (29.0–33.0) | 38/30 |
| **Salinity (ppt)** | 51.7 ± 0.4 (46.0–55.0) | 49.3 ± 0.5 (44.0–54.0) | 38/30 |
| **Inflow salinity (ppt)** | 42.3 ± 0.4 (38.0–46.0) | 46.6 ± 0.7 (41.0–52.0) | 38/30 |
| **Salinity excess (ppt)** | 9.4 ± 0.4 (4.0–13.0) | 2.7 ± 0.4 (−2.0–8.0) | 38/30 |
| **pH** | 8.65 ± 0.03 (8.30–8.90) | 8.67 ± 0.04 (8.30–9.00) | 38/30 |
| **DO (mg L<sup>−1</sup>)** | 3.70 ± 0.12 (2.80–4.37) | 3.75 ± 0.10 (3.25–4.37) | 12/12 |
| **Chlorophyll a (µg L<sup>−1</sup>)** | 40.8 ± 3.6 (23.8–64.6) | 24.6 ± 6.4 (0.0–88.1) | 16/15 |
| **TAN (mg L<sup>−1</sup>)** | 0.21 ± 0.04 (0.03–1.12) | 0.15 ± 0.03 (0.02–0.37) | 25/17 |
| **Phosphate (mg L<sup>−1</sup>)** | 0.058 ± 0.030 (0.002–0.588) | 0.018 ± 0.003 (0.009–0.036) | 19/9 |
| **Total iron (mg L<sup>−1</sup>)** | 0.31 ± 0.06 (0.04–1.18) | 0.31 ± 0.05 (0.07–0.96) | 24/16 |
| **Total alkalinity (mg L<sup>−1</sup>)** | 208 ± 12 (148–278) | 191 ± 10 (152–258) | 13/11 |
| **Total hardness (mg L<sup>−1</sup>)** | 8681 ± 166 (7608–9630) | 7144 ± 535 (3604–9129) | 13/11 |
| **Nitrite detected (samples)** | 8 of 25 (max 0.004) | 3 of 17 (max 0.069) | 25/17 |

Values are mean ± *SE* (range); *n* = number of pond samples (Lake Manzala / Mediterranean). DO is based on monthly pond means. Salinity excess = pond salinity minus inflow salinity on the same date. TAN, total ammonia nitrogen.

### 3.2. Weather During the 2024 Season

Weather over the season is summarized in Tables 2 and 3 and Figure 1. No rainfall was recorded. Mean daily air temperature over June–December was 26.44 ± 0.39 °C, with monthly means above 30 °C from June to August. Solar radiation and ET₀ were highest in June and declined steadily, from a monthly mean ET₀ of 8.65 mm day⁻¹ in June (daily maximum 11.62 mm day⁻¹ on 6 June) to 2.53 mm day⁻¹ in December. Between 1 June and 30 September, maximum air temperature reached at least 35 °C on 95 of 122 days. Wind speed was moderate (mean 3.40 m s⁻¹).

### 3.3. Pond Water Quality

Pond WQ is summarized by inflow source in Table 4. Every pond sample taken between June and harvest had a salinity above 40 ppt (range 44–55 ppt), and 54% exceeded 50 ppt. Ponds were consistently saltier than their inflow water (Figure 2a), but the salinity excess was much larger in the Lake Manzala ponds (9.4 ± 0.4 ppt) than in the Mediterranean ponds (2.7 ± 0.4 ppt). In the mixed model, pond salinity rose by 0.56 ppt for each 1 ppt increase in inflow salinity (*SE* 0.08; *p* < 0.001), whereas the 14-day mean ET₀ had no significant effect (−0.29 ppt per mm day⁻¹; *SE* 0.15; *p* = 0.054).

**Figure 2.**
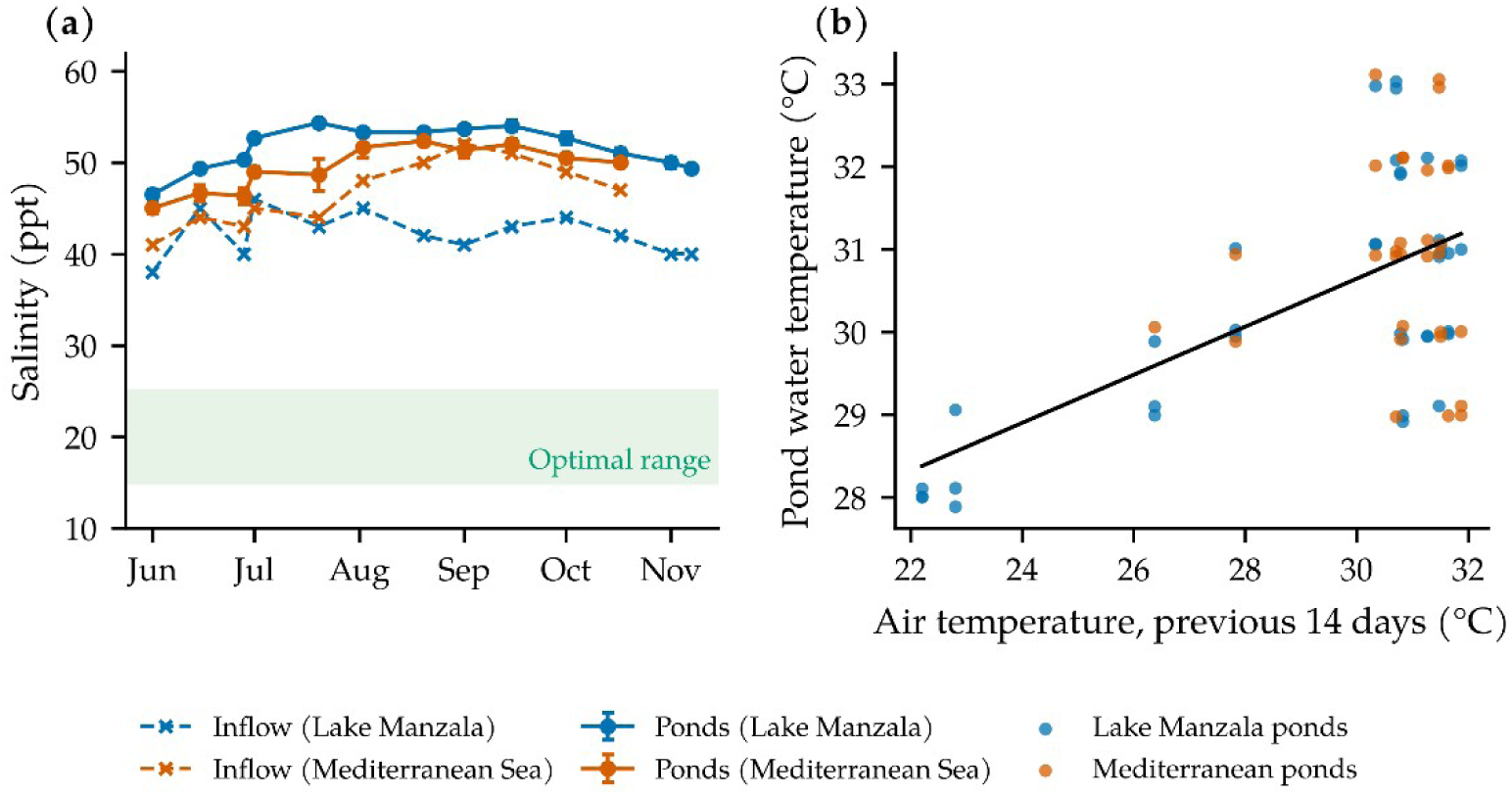
Salinity and temperature of the ponds in relation to inflow water and weather, June to harvest 2024: (a) salinity of pond water (mean ± *SE* of three ponds) and inflow water for ponds supplied from Lake Manzala (A–C) and the Mediterranean Sea (D–F); the shaded band marks the 15–25 ppt range commonly considered optimal for *L. vannamei*; (b) pond water temperature against mean air temperature over the 14 days before sampling (*n* = 68 pond samples; points jittered vertically by up to ±0.12 °C because temperature was recorded to the nearest degree); the line is the least-squares fit.

Pond water temperature ranged from 28 to 33 °C and followed the mean air temperature of the previous 14 days (*r* = 0.58, *n* = 68; mixed-model slope 0.29 °C per °C, *SE* 0.05, *p* < 0.001; Figure 2b). pH stayed between 8.3 and 9.0. Monthly mean DO ranged from 2.8 to 4.4 mg L⁻¹ and was below 4 mg L⁻¹ in 79% of pond-months; it fell from 4.13 mg L⁻¹ in June to 3.39 mg L⁻¹ in September. TAN was generally low (pond-month means ≤ 0.43 mg L⁻¹; highest single value 1.12 mg L⁻¹), and nitrite was detected in only 11 of 42 chemical samples (maximum 0.069 mg L⁻¹). Chlorophyll *a* was higher in the Lake Manzala ponds (40.8 ± 3.6 µg L⁻¹) than in the Mediterranean ponds (24.6 ± 6.4 µg L⁻¹).

### 3.4. Growth and Production (June–September 2024)

Monthly growth is summarized in Table 5 and Figure 3. Mean body weight increased steadily from 2.11 ± 0.14 g in June to 15.39 ± 0.56 g in September. Monthly weight gain rose from 2.10 ± 0.14 g in June to a peak of 6.05 ± 0.50 g in August and then fell to 4.90 ± 0.26 g in September. SGR was highest in June (17.41 ± 0.87% day⁻¹), reflecting growth from the small post-larval stocking weight, and declined to 1.29 ± 0.09% day⁻¹ by September. Biomass gain rose from 99.65 ± 18.59 kg ha⁻¹ in June to 275.70 ± 39.28 kg ha⁻¹ in August and then declined to 230.65 ± 40.51 kg ha⁻¹ in September. Month had a strong effect on both weight gain (*F*₃,₁₅ = 39.04, *p* < 0.001) and biomass gain (*F*₃,₁₅ = 22.08, *p* < 0.001). Pond had no effect on weight gain (*F*₅,₁₅ = 0.82, *p* = 0.554) but did affect biomass gain (*F*₅,₁₅ = 8.02, *p* = 0.001). Monthly biomass gain was higher in the Mediterranean ponds (+95.3 kg ha⁻¹; *SE* 35.2; *p* = 0.007).

**Figure 3.**
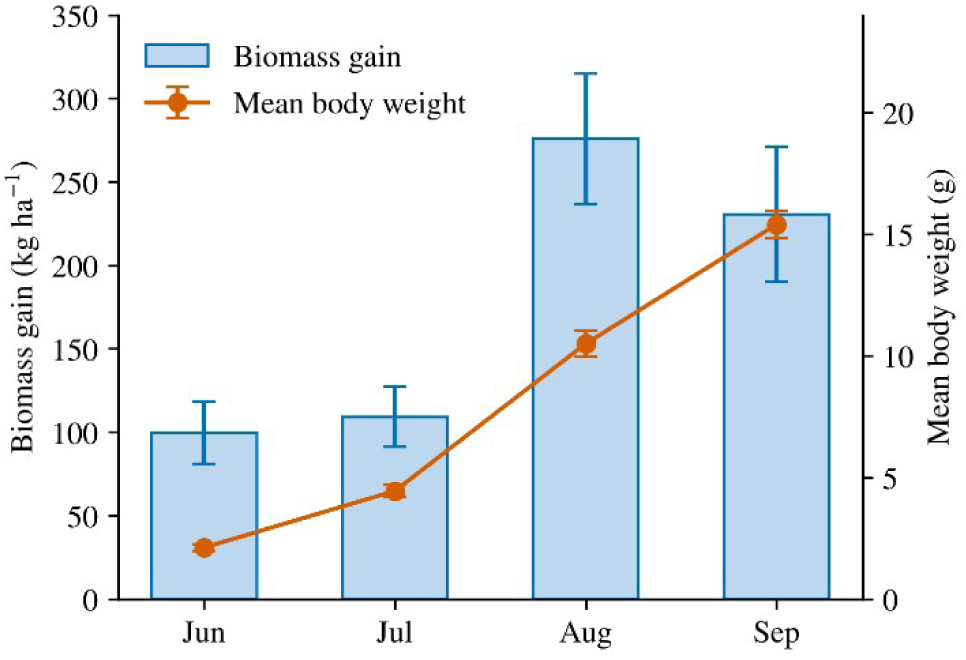
Mean body weight (g; right axis) and biomass gain per unit area (kg ha⁻¹; left axis) of *L. vannamei* during the active culture period (June–September 2024). Values are monthly means ± *SE* across six ponds.

**Table 5.**
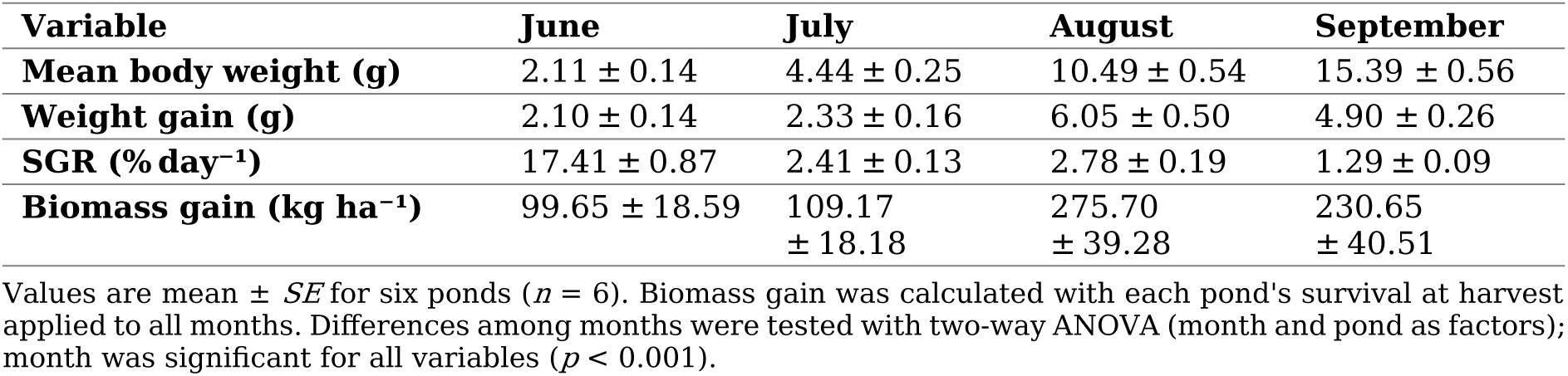
Monthly shrimp growth and production during the active production period (June– September 2024), DTZ, Port Said.

### 3.5. Growth in Relation to Weather

Across the 42 growth intervals, ADG was lower when the mean ET₀ of the interval was higher (−0.044 g day⁻¹ per mm day⁻¹; *p* = 0.001). However, ET₀ declined through the season while the shrimp grew, so interval ET₀ and log body weight were almost perfectly confounded (*r* = − 0.92). With body weight in the model, the ET₀ effect on ADG was no longer significant (*p* = 0.263), whereas SGR still decreased with ET₀ (−0.96% day⁻¹ per mm day⁻¹; *p* = 0.043) in addition to the expected decline with size (*p* < 0.001). Air temperature over the interval was not related to ADG once size was included (*p* = 0.454).

### 3.6. Water Quality and Production Within Months

After removing the monthly means, biomass gain was negatively correlated with salinity (*r* = −0.52, *n* = 24, *p* = 0.010) and chlorophyll *a* (*r* = −0.63, *n* = 16, *p* = 0.009) (Figure 4a). Weight gain was positively correlated with water temperature (*r* = 0.43, *n* = 24, *p* = 0.037) (Figure 4b). No other water-quality variable was related to either production variable within months (all *p* > 0.10). Among WQ variables, DO was positively correlated with chlorophyll *a* (*r* = 0.61, *n* = 16, *p* = 0.012), and chlorophyll *a* was negatively correlated with TAN (*r* = −0.61, *n* = 16, *p* = 0.012). The negative correlation between DO and salinity seen in the raw monthly data (ρ = −0.50, *p* = 0.012) disappeared within months (*r* = 0.07, *p* = 0.748).

**Figure 4.**
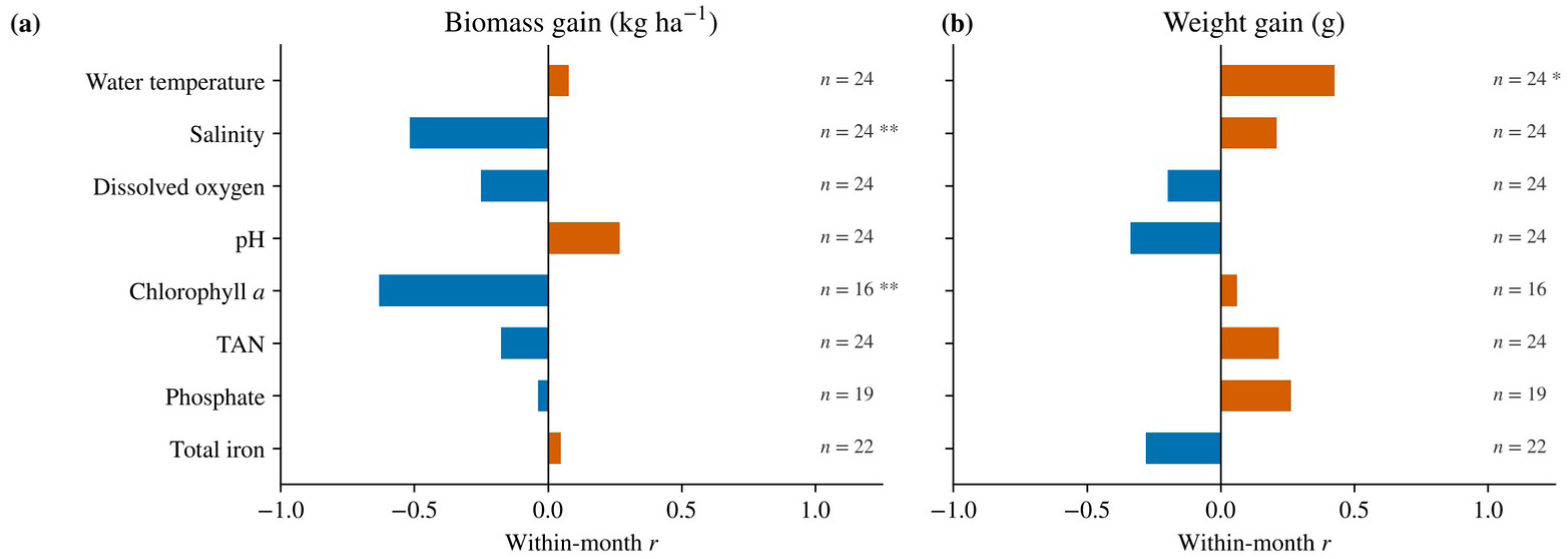
Within-month correlations between pond water quality and (a) monthly biomass gain and (b) monthly weight gain, June–September 2024. Correlations were calculated after subtracting each month’s mean from every variable, so they reflect differences among ponds rather than the shared seasonal trend. *n* = number of pond-months with data; * *p* < 0.05; ** *p* < 0.01. Nitrite was excluded because it was below detection in most samples.

### 3.7. Harvest Performance and Inflow Source

Harvest results are given in Table 6 and Figure 5; the comparison between inflow sources was reported previously [17] and is summarized here only as context for the framework. Survival ranged from 28% to 46% and final weight from 13.3 to 17.4 g. Consistent with [17], the Mediterranean ponds had higher survival (mean 43% vs. 30%), faster weekly weight gain (0.82 vs. 0.56 g week⁻¹), and about twice the yield (1040 vs. 524 kg ha⁻¹) of the Lake Manzala ponds, despite a shorter culture period. Yield also rose with stocking density across the six ponds (*r* = 0.89), and the Mediterranean ponds were, on average, stocked more densely (14.4 vs. 11.1 PL m^-2^).

**Figure 5.**
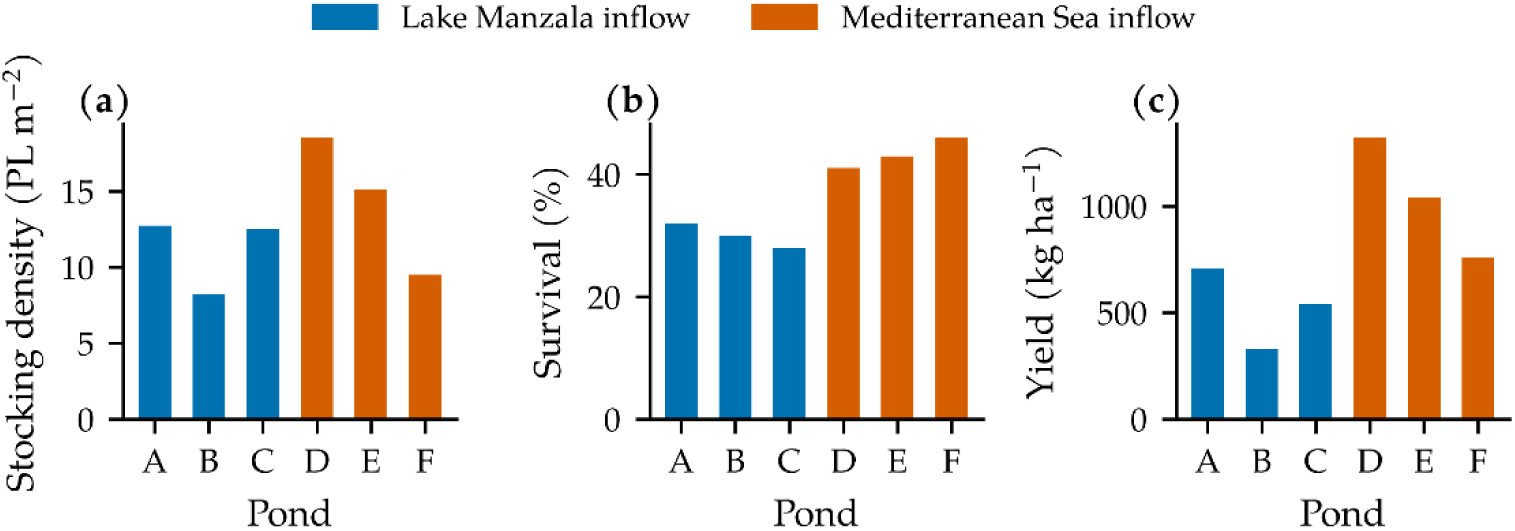
Stocking density (a), survival at harvest (b), and yield (c) of the six ponds, grouped by inflow water source. Data previously reported in [17].

**Table 6.**
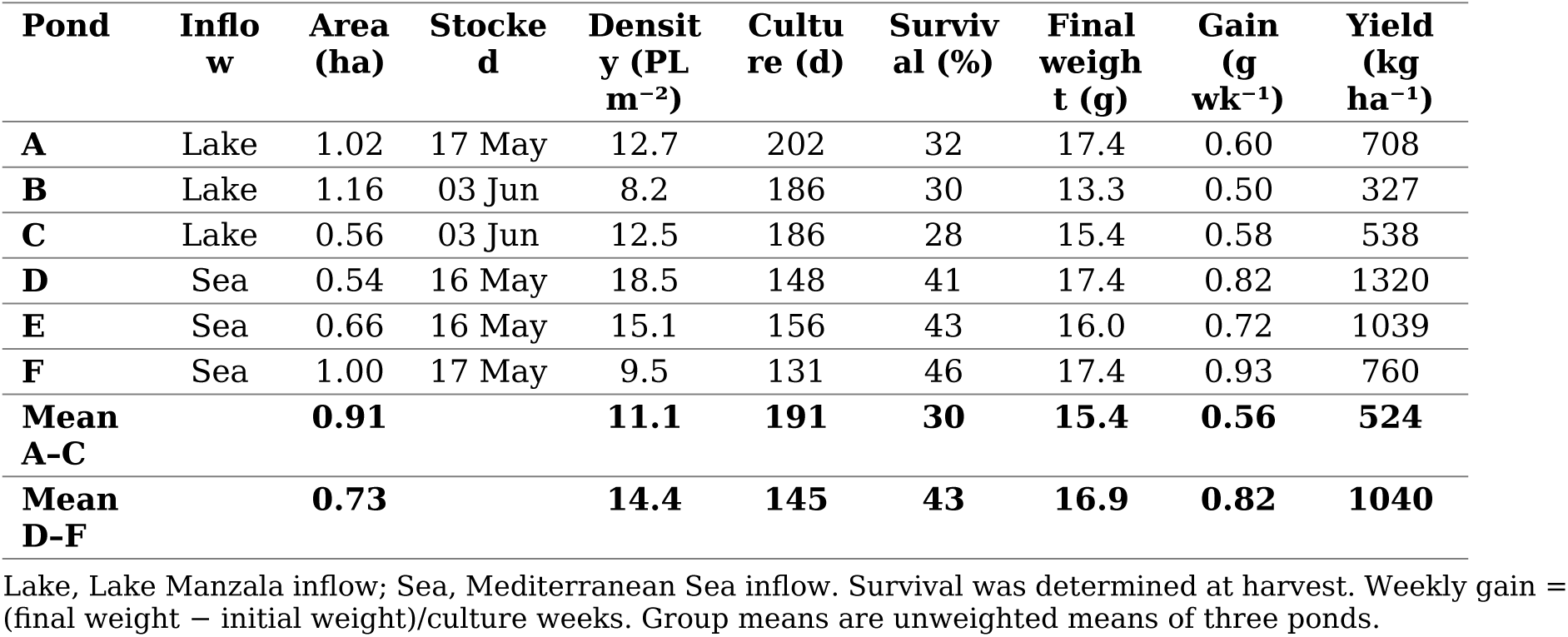
Stocking and harvest performance of the six ponds, 2024. Data previously reported in [17].

| **Pond** | **Inflow** | **Area (ha)** | **Stocked** | **Density (PL m<sup>−2</sup>)** | **Culture (d)** | **Survival (%)** | **Final weight (g)** | **Gain (g wk<sup>−1</sup>)** | **Yield (kg ha<sup>−1</sup>)** |
|---|---|---|---|---|---|---|---|---|---|
| **A** | Lake | 1.02 | 17 May | 12.7 | 202 | 32 | 17.4 | 0.60 | 708 |
| **B** | Lake | 1.16 | 03 Jun | 8.2 | 186 | 30 | 13.3 | 0.50 | 327 |
| **C** | Lake | 0.56 | 03 Jun | 12.5 | 186 | 28 | 15.4 | 0.58 | 538 |
| **D** | Sea | 0.54 | 16 May | 18.5 | 148 | 41 | 17.4 | 0.82 | 1320 |
| **E** | Sea | 0.66 | 16 May | 15.1 | 156 | 43 | 16.0 | 0.72 | 1039 |
| **F** | Sea | 1.00 | 17 May | 9.5 | 131 | 46 | 17.4 | 0.93 | 760 |
| **Mean A–C** |  | **0.91** |  | **11.1** | **191** | **30** | **15.4** | **0.56** | **524** |
| **Mean D–F** |  | **0.73** |  | **14.4** | **145** | **43** | **16.9** | **0.82** | **1040** |

Lake, Lake Manzala inflow; Sea, Mediterranean Sea inflow. Survival was determined at harvest. Weekly gain = (final weight − initial weight)/culture weeks. Group means are unweighted means of three ponds.

## 4. Discussion

This pilot study used routine farm records and freely available weather data to link climate, pond conditions, and shrimp production on a commercial farm in a Mediterranean coastal wetland. Three findings stand out. Weather strongly influenced seasonal pond conditions and was a useful predictor of pond temperature. Evaporative demand was associated with slower specific growth, although this relationship could not be fully separated from shrimp size within a single production cycle. Much of the observed variation in production appeared to reflect pond-level factors, including inflow source, stocking density, and phytoplankton dynamics. Climate-informed management of this kind is increasingly seen as necessary to keep aquaculture productive under environmental stress [19,26,43,44], and earlier frameworks have been mostly conceptual or regional [34,35].

Deltaic systems such as the DTZ are highly dynamic. Rising temperatures, variable salinity, and altered hydrology are widely reported constraints on sustainable production [2–5,7], and exchange between Lake Manzala and the Mediterranean Sea, together with SLR, tidal exchange, and human inputs, adds further instability and disease risk [8,10,45–50].

The most striking condition on the farm was salinity. All pond samples were above 40 ppt and more than half were above 50 ppt, well outside the range usually considered favorable for *L. vannamei* [22,23]. Shrimp were therefore growing under continuous osmotic load, which probably contributed to the modest survival (28–46%) observed in all ponds. Pond salinity depended mainly on inflow salinity, and the ponds were always saltier than the water entering them. The salinity excess was approximately three times greater in the Lake Manzala ponds than in the Mediterranean-fed ponds (9.4 vs. 2.7 ppt). This pattern indicates a greater degree of salt accumulation in Lake Manzala ponds over the production cycle, reflecting the cumulative balance between evaporation and water renewal. Because quantitative records of water exchange were unavailable, the mechanisms responsible for this difference cannot be determined. Nevertheless, the findings highlight the importance of inflow-water characteristics and hydrological management in shaping pond salinity under highly evaporative conditions.

Over a single season, salinity behaves as a slow, accumulating variable that reflects the long-term balance between evaporation and water renewal, rather than the weather of the previous two weeks. Once inflow salinity was accounted for, 14-day ET₀ had no significant effect on pond salinity. This most likely reflects top-up and exchange during the hottest periods, which diluted the ponds when evaporation was highest. In managed ponds, then, the expected effect of evaporation on salinity is partly masked by management, and ET₀ needs to be read together with water-exchange records [15,30,32,51].

Pond temperature followed air temperature with a lag of about two weeks, which supports the use of weather data as an early signal for thermal conditions in ponds [28,29,52]. Pond temperatures stayed between 28 and 33 °C, within or close to the upper end of the range in which *L. vannamei* grows well [22,23], and ponds that were slightly warmer within a month also had higher weight gain. Heat itself therefore did not appear to limit growth in 2024, although the margin above 33 °C is small and is likely to narrow in hotter years.

The negative association between ET₀ and growth is the key candidate signal of the framework. The strong collinearity between ET₀ and shrimp size highlights a common limitation of single-cycle aquaculture datasets, where environmental conditions and animal development progress simultaneously. Consequently, ET₀ should presently be interpreted as a candidate monitoring indicator rather than a confirmed causal driver of growth performance. Validation across additional production cycles and farms is required.

Within a single cycle, the hottest and most evaporative weeks coincide with the earliest culture stage. Interval ET₀ and body size were almost perfectly correlated (*r* = −0.92), so their effects cannot be cleanly separated. After adjusting for size, SGR still declined with ET₀, while ADG did not. One plausible mechanism is the combination of high evaporation with already hypersaline water, which would raise osmoregulatory costs when evaporative demand peaks [23,53]. A second season with a different weather pattern, or staggered stocking, would be needed to confirm it.

Within months, ponds that produced more biomass had lower salinity and lower chlorophyll *a*. Because individual growth did not differ between ponds, these were mainly ponds holding more shrimp, through higher stocking density and survival. The salinity link agrees with the osmotic load discussed above: the less saline Mediterranean-fed ponds also had the highest survival. The chlorophyll link most likely reflects a larger standing stock grazing or otherwise suppressing the phytoplankton, rather than low chlorophyll causing higher production. The positive correlation between DO and chlorophyll *a* and the negative correlation between chlorophyll *a* and TAN fit the usual picture of phytoplankton producing oxygen and taking up ammonia [22,54,55]. DO was below 4 mg L⁻¹ in most pond-months and declined through the season as biomass increased, so aeration capacity is likely to become limiting as stocking density rises [19,54].

Nitrogen compounds did not appear to limit production. TAN stayed low and nitrite was below detection in most samples. The few detectable nitrite values were too sparse to show whether nitrite formed in the ponds or entered with the inflow water, and nitrate was not measured, so the nitrogen cycle could not be followed in full [56,57].

The two inflow sources were associated with clear differences at harvest. The Mediterranean ponds had higher survival, faster weekly growth, and about twice the yield of the Lake Manzala ponds, which agrees with an earlier comparison of water sources in the same area [17]. These differences cannot be attributed to water source alone, however. The Mediterranean ponds were also stocked more densely and, on average, earlier, and they were harvested about two months sooner, before late-season cooling. Monthly biomass gain was also higher in the Mediterranean ponds, but with three ponds per source, and source confounded with stocking density and timing, the comparison remains descriptive. Production differences among ponds were influenced by stocking density and survival. Although biomass production differed significantly among ponds, individual shrimp exhibited similar growth rates. This finding indicates that variation in harvest biomass was driven primarily by differences in shrimp abundance, resulting from stocking density and survival, rather than by differences in individual growth performance.

Farm management sits between the weather and the pond. Aeration, water exchange, and feeding were adjusted during the cycle in response to observed conditions, and these responses can either buffer or amplify weather effects. The salinity results show this directly. Because management records were not analyzed quantitatively in this pilot, the framework cannot yet separate weather effects from management responses. Logging daily aeration hours, exchange volumes, and feed inputs alongside weather data would allow these effects to be modeled explicitly at the next stage.

In practice, the results point to a few simple steps. Farmers can use forecast air temperature as an early warning for pond temperature. Weekly ET₀ can serve as a prompt to check salinity and plan water exchange. DO should be watched closely as standing biomass increases, especially in late summer. For policymakers, the results support investment in local climate information and extension services, which shape the adaptation choices available to shrimp farmers [58]. For researchers, the framework can be extended with Internet of Things (IoT) sensors, real-time data platforms, and predictive models [36].

The framework also has broader relevance for climate adaptation and sustainable aquaculture governance. By combining freely available meteorological data with routine farm observations, it offers a practical pathway for integrating climate information services into aquaculture management. Such approaches can strengthen adaptive capacity under SDG 13, improve resource-use efficiency under SDG 6, support resilient food production under SDG 2, and contribute to reducing environmental pressures on coastal ecosystems consistent with SDG 14. The framework may be particularly valuable for small and medium aquaculture enterprises that lack access to advanced environmental monitoring infrastructure.

This study has several limitations. It covers six ponds on one farm in a single, rainless production cycle, so the results cannot yet be generalized to other farms, regions, or years. Weather variables were identical for all ponds on a given date, so the number of independent weather values is small (13 sampling dates and seven growth intervals). Culture stage and season changed together, which limits inference on growth. Temperature and salinity were recorded as whole numbers, DO was available only as monthly means, and survival was known only at harvest, so monthly biomass gain assumes that each pond’s harvest survival applied throughout the cycle. The ponds also differed in inflow source, stocking density, and culture length, which are confounded with each other. Scaling up the framework will require multi-farm, multi-season data; continuous sensor records of DO, temperature, and salinity; inlet-versus-pond sampling of nitrogen compounds; periodic survival estimates; and management logs. Because all ponds experienced the same weather conditions on a given date, climatic effects should not be interpreted as independent experimental replicates.

## 5. Conclusions

This pilot study demonstrates the operational feasibility of a climate-informed monitoring framework that integrates routine farm records with freely available weather information for commercial shrimp farming in Egyptian Mediterranean wetlands. Air temperature during the preceding two weeks was a useful predictor of pond temperature, whereas high evaporative demand was associated with reduced specific growth, although this relationship could not be separated completely from shrimp size within a single production cycle. Pond salinity remained persistently hypersaline and depended primarily on inflow-water characteristics. Differences in production among ponds appeared to reflect stocking density, survival, inflow source, and pond ecological conditions more strongly than short-term weather variation. The findings indicate that ET₀ and air temperature may provide practical low-cost inputs for climate-informed monitoring and early-warning systems when interpreted alongside salinity, dissolved oxygen, and management information. Rather than providing definitive evidence of climate impacts, this study identifies candidate indicators and analytical approaches that warrant validation across multiple farms, production cycles, and climatic conditions.

## Supplementary Materials

The following supporting information is available with this preprint. File S1 (Microsoft Excel): daily station (HEPS) and satellite (NASA POWER) weather records, FAO-56 ET₀ calculations, and pond and inflow water quality data for 2024. File S2 (Microsoft Excel): growth, production, and harvest data, cleaned analysis datasets, and the outputs of all statistical analyses reported in this paper.

## Author Contributions

Conceptualization, E.M.I.; methodology, S.S., M.H.E. and E.M.I.; validation, E.M.I. and M.M.Z.; formal analysis, H.A.A. and E.M.I.; investigation, S.S., M.H.E. and E.M.I.; resources, S.S.; data curation, E.M.I.; writing—original draft preparation, E.M.I.; writing—review and editing, E.M.I., S.S. and M.M.Z.; visualization, E.M.I.; supervision, E.M.I. and M.M.Z. All authors have read and agreed to the published version of the manuscript.

## Funding

This research received no external funding.

## Institutional Review Board Statement

Ethical review and approval were not required for this study because it was observational, relied on routine farm monitoring of an invertebrate species, and involved no experimental intervention. Shrimp were handled briefly under minimal-stress conditions and returned to the ponds immediately after weighing.

## Informed Consent Statement

Not applicable.

## Data Availability Statement

All data supporting the findings of this study are included in the article and in Files S1 and S2. Further information is available from the corresponding authors on reasonable request.

## Acknowledgments

The authors thank the owners and technical staff of the shrimp farm at Dibah Village, DTZ, Port Said Governorate, Egypt, for access to the farm, operational support, and help with environmental monitoring throughout the study. During the preparation of this manuscript, the authors used Claude (Anthropic) to check language, convert references to journal style, and recheck statistical calculations against the raw data files. The authors have reviewed and edited the output and take full responsibility for the content of this publication.

## Conflicts of Interest

The authors declare no conflicts of interest.

## Notes

### Competing Interest Statement

The authors have declared no competing interest.

## References

1. Shaalan, M.; El-Mahdy, M.; Saleh, M.; El-Matbouli, M. Aquaculture in Egypt: Insights on the Current Trends and Future Perspectives for Sustainable Development. Rev. Fish. Sci. Aquac. 2018, 26, 99–110. 10.1080/23308249.2017.1358696

2. Ahmed, N.; Thompson, S. The Blue Dimensions of Aquaculture: A Global Synthesis. Sci. Total Environ. 2019, 652, 851–861. 10.1016/j.scitotenv.2018.10.163

3. Mehrim, A.I.; Refaey, M.M. An Overview of the Implications of Climate Change on Fish Farming in Egypt. Sustainability 2023, 15, 1679. 10.3390/su15021679

4. Moss, A.; Peh, J.H.; Afiqah-Aleng, N.; Chandra Segaran, T.; Gao, H.; Wang, P.; Handayani, K.S.; Lananan, F.; Wei, L.S.; Fitzer, S.; Azra, M.N. Aquaculture and Climate Change: A Data-Driven Analysis. *Ann*. Anim. Sci. 2025, 25, 547–568. 10.2478/aoas-2024-0085

5. Yacout, D.M.M.; Khalil, H.H.; Yacout, M.M. Climate Change Impacts on Egyptian Aquaculture: Challenges, Opportunities, and Research Gaps. Front. Sustain. Food Syst. 2025, 9, 1527798. 10.3389/fsufs.2025.1527798

6. Symeonidou, S.; Mente, E. Water Consumption and the Water Footprint in Aquaculture: A Review. Water 2024, 16, 3376. 10.3390/w16233376

7. Cao, T.T.; Nguyen, K.L.P.; Le, H.A.; Eppe, G. The Integrating Impacts of Extreme Weather Events and Shrimp Farming Practices on Coastal Water Resource Quality in Ninh Thuan Province, Vietnam. Sustainability 2024, 16, 5701. 10.3390/su16135701

8. Ismail, E.M.; Kadry, M.; Elshafiee, E.A.; Ragab, E.; Morsy, E.A.; Rizk, O.; Zaki, M.M. Ecoepidemiology and Potential Transmission of *Vibrio cholerae* among Different Environmental Niches: An Upcoming Threat in Egypt. Pathogens 2021, 10, 190. 10.3390/pathogens10020190

9. El Zlitne, R.A.; Sharaf, M.S.; Eissa, A.E.; Abdelbaky, A.; Salem, H.M.;, et al. Heavy Metals Concentration Patterns in the Atlantic Horse Mackerel (*Trachurus trachurus*), the Round Sardinella (*Sardinella aurita*) and the Common Pandora (*Pagellus erythrinus*) from Northwestern Egyptian Coasts. Egypt. J. Aquat. Biol. Fish. 2022, 26, 63–81. 10.21608/ejabf.2022.214549

10. El Zlitne, R.A.; Eissa, A.E.;, et al. Vibriosis Triggered Mass Kills in Pacific White Leg Shrimp (*Litopenaeus vannamei*) Reared at Some Egyptian Earthen Pond-Based Aquaculture Facilities. Egypt. J. Aquat. Biol. Fish. 2022, 26, 261–277. 10.21608/ejabf.2022.239758

11. FAO. FAO Yearbook. Fishery and Aquaculture Statistics 2022; FAO: Rome, Italy, 2025. 10.4060/cd4312en

12. Lakes and Fish Resources Protection and Development Agency (LFRPDA). Fish Statistics Yearbook 2022; LFRPDA: Cairo, Egypt, 2025.

13. Nile Basin Initiative. Wetlands and Biodiversity Baseline Report for Nile Egypt; Nile Basin Initiative Secretariat: Entebbe, Uganda, 2009.

14. Negm, A.M.; Bek, M.A.; Abdel-Fattah, S. (Eds.) Egyptian Coastal Lakes and Wetlands: Part I—Characteristics and Hydrodynamics; The Handbook of Environmental Chemistry; Springer: Cham, Switzerland, 2019; Volume 71. 10.1007/978-3-319-93590-4

15. Zaghloul, F.A.; Ghobrial, M.G.; Hussein, N.R.; Deghady, E.E.D.; Hussein, M.M.A. Long-Term Monitoring of Water Quality and Phytoplankton Community Structure of Lake Manzala, Mediterranean Coast of Egypt. Sci. Afr. 2024, 26, e02345. 10.1016/j.sciaf.2024.e02345

16. Hussein, M.A.; Eissa, A.E.; Eltarabily, R.M.; Abdelghany, M.F.; Elnakeeb, M.A.; Ismail, E.M.; Ragab, R.H.; Dessouki, A.A. Poor Water Quality as a Trigger of Harmful Algal Blooms in Lake Manzala. Mansoura Vet. Med. J. 2024, 25, 1. 10.35943/2682-2512.1237

17. Elsawaf, M.H.; Ismail, E.M.; Abdelrahman, H.A.; Sadek, S.; Zaki, M.M. Effect of Different Water Sources on Pond Water Quality, Growth, and Production Performance of Whiteleg Shrimp (*Litopenaeus vannamei*) in Deeba Triangle, Egypt: A Comparative Field Study. Vet. Med. J. (Giza) 2025, 71, 55–68. 10.21608/vmjg.2025.410258.1051

18. Yahya, E.M.; Ismail, E.M.; Omar, T.M.Y.; Tork, I.M.; Mohamed, A.A.A.; Abd El Megeed, O.H.; Zaki, M.M. Eco-Toxicological Assessment of Heavy Metals in Water, Sediment, and *Oreochromis niloticus* from the Nile River System: Water Quality Status, Bioaccumulation Patterns, and One Health Implications in Egypt. Vet. Med. J. (Giza) 2026, 72, 120–163. 10.21608/vmjg.2026.508297.1068

19. Boyd, C.E.; Tucker, C.S. *Pond Aquaculture Water Quality Management*; Springer: Boston, MA, USA, 1998. 10.1007/978-1-4615-5407-3

20. Nguyen, T.A.T.; Nguyen, K.A.T.; Jolly, C. Is Super-Intensification the Solution to Shrimp Production and Export Sustainability? Sustainability 2019, 11, 5277. 10.3390/su11195277

21. Parappurathu, S.; Menon, M.; Jeeva, C.; Belevendran, J.; Anirudhan, A.; Lekshmi, P.S.S.; et al. Sustainable Intensification of Small-Scale Mariculture Systems: Farm-Level Insights from the Coastal Regions of India. Front. Sustain. Food Syst. 2023, 7, 1078314. 10.3389/fsufs.2023.1078314

22. Chakravarty, M.S.; Ganesh, P.R.C.; Amarnath, D.; Shanthi Sudha, B.; Srinu Babu, T. Spatial Variation of Water Quality Parameters of Shrimp (*Litopenaeus vannamei*) Culture Ponds at Narsapurapupeta, Kajuluru and Kaikavolu Villages of East Godavari District, Andhra Pradesh. Int. J. Fish. Aquat. Stud. 2016, 4, 390–395.

23. Sadek, M.F.; Nabawi, S.S. Effect of Water Salinity on Growth Performance, Survival Percentage, Feed Utilization and Body Chemical Composition of the Pacific White Shrimp, Litopenaeus vannamei Juveniles. Egypt. J. Aquat. Biol. Fish. 2021, 25, 465–478. 10.21608/ejabf.2021.190788

24. Nguyen, K.A.T.; Nguyen, T.A.T.; Jolly, C.; Nguelifack, B.M. Economic Efficiency of Extensive and Intensive Shrimp Production under Conditions of Disease and Natural Disaster Risks in Khánh Hòa and Trà Vinh Provinces, Vietnam. Sustainability 2020, 12, 2140. 10.3390/su12052140

25. Hajji, A.L.; Lucas, K.N. Anthropogenic Stressors and the Marine Environment: From Sources and Impacts to Solutions and Mitigation. Mar. Pollut. Bull. 2024, 205, 116557. 10.1016/j.marpolbul.2024.116557

26. Adhikari, S.; Chaudhari, A.; Barlaya, G.; Rathod, R.; Mandal, R.N.; Ikmail, S.;, et al. Adaptation and Mitigation Strategies of Climate Change Impact in Freshwater Aquaculture in Some States of India. *J*. Fish. Sci. 2018, 12, 16–21. 10.21767/1307-234X.1000142

27. Alam, S.M.A.; Sarkar, M.S.I.; Miah, M.M.A.; Rashid, H. Management Strategies for Nile Tilapia (*Oreochromis niloticus*) Hatchery in the Face of Climate Change-Induced Rising Temperature. Aquac. Stud. 2021, 21, 55–62. 10.4194/2618-6381-v21_2_02

28. Resnick, D.; Baethgen, W.; Hossain, P.R.; Kadam, S. Exploration of a Model Driven by Climate to Simulate Pond Water Temperature in Aquaculture Systems. Front. Clim. 2024, 6, 1440671. 10.3389/fclim.2024.1440671

29. Ismail, E.M.; Aly, M.A.; Farag, H.S.; Kamel, S.; Fahim, K.M. Heat Stress in Dairy Buffalo: Biometeorological, Molecular, and Adaptive Strategies for Climate Change Resilience in Subtropical Regions. Vet. Res. Commun. 2026, 50, 107. 10.1007/s11259-025-11009-y

30. Ariadi, H.; Azril, M.; Mujtahidah, T. Water Quality Fluctuations in Shrimp Ponds during Dry and Rainy Seasons. Croat. J. Fish. 2023, 81, 127–137. 10.2478/cjf-2023-0014

31. Javan, K.; Mirabi, M.; Hamidi, S.A.; Darestani, M.; Altaee, A.; Zhou, J. Enhancing Environmental Sustainability in a Critical Region: Climate Change Impacts on Agriculture and Tourism. *Civ*. Eng. J. 2023, 9, 2630–2648. 10.28991/CEJ-2023-09-11-01

32. Mustafa, A.; Paena, M.; Tarunamulia, T.; Kamariah, K.; Ratnawati, E.; Athirah, A.; Asaf, R.; Tahe, S.; Makmur, M.; Taukhid, I.; Syaichudin, M.; Akmal, A.; Hamzah, H.; Albasri, H. Water Quality Changes in the Coastal Area of Intensive Whiteleg Shrimp Brackish Water Pond Aquaculture. J. Water Land Dev. 2024, 61, 130–142. 10.24425/jwld.2024.150267

33. Siddique, M.A.B.; Mahalder, B.; Haque, M.M.; Ahammad, A.K.S. Impact of Climatic and Water Quality Parameters on Tilapia (*Oreochromis niloticus*) Broodfish Growth: Integrating ARIMA and ARIMAX for Precise Modeling and Forecasting. PLoS ONE 2025, 20, e0313846. 10.1371/journal.pone.0313846

34. Hossain, P.R.; Amjath-Babu, T.S.; Krupnik, T.J.; Braun, M.; Mohammed, E.Y.; Phillips, M. Developing Climate Information Services for Aquaculture in Bangladesh: A Decision Framework for Managing Temperature and Rainfall Variability-Induced Risks. Front. Sustain. Food Syst. 2021, 5, 677069. 10.3389/fsufs.2021.677069

35. Montes, C.; Acharya, N.; Hossain, P.R.; Amjath-Babu, T.S.; Krupnik, T.J.; Quamrul Hassan, S.M. Developing a Framework for an Early Warning System of Seasonal Temperature and Rainfall Tailored to Aquaculture in Bangladesh. Clim. Serv. 2022, 26, 100292. 10.1016/j.cliser.2022.100292

36. Liu, L.; Cheng, W.; Kuo, H.-W. A Narrative Review on Smart Sensors and IoT Solutions for Sustainable Agriculture and Aquaculture Practices. Sustainability 2025, 17, 5256. 10.3390/su17125256

37. United Nations. Transforming Our World: The 2030 Agenda for Sustainable Development; A/RES/70/1; United Nations General Assembly: New York, NY, USA, 2015. Available online: https://sdgs.un.org/2030agenda (accessed on 20 July 2025).

38. NASA Langley Research Center. POWER Project Data Access Viewer, Version 9: Daily Agroclimatology Data for 31.3647° N, 32.0544° E, June–December 2024. Available online: https://power.larc.nasa.gov/data-access-viewer/ (accessed on 20 July 2025).

39. Weather Underground; Tutiempo Network. Historical Daily Weather Observations for Port Said International Airport (El Gamil), Egypt (ICAO: HEPS; WMO ID 62337), June–December 2024. Available online: https://www.wunderground.com/weather/eg/portsaid and https://en.tutiempo.net/climate (accessed on 20 July 2025).

40. Allen, R.G.; Pereira, L.S.; Raes, D.; Smith, M. *Crop Evapotranspiration: Guidelines for Computing Crop Water Requirements*; FAO Irrigation and Drainage Paper 56; FAO: Rome, Italy, 1998. Available online: https://www.fao.org/3/x0490e/x0490e00.htm (accessed on 20 July 2025).

41. Newton, I.H.; Islam, G.M.T.; Islam, A.S.; Razzaque, S.; Bala, S.K. A Conjugate Application of MODIS/Terra Data and Empirical Method to Assess Reference Evapotranspiration for the Southwest Region of Bangladesh. Environ. Earth Sci. 2021, 80, 223. 10.1007/s12665-021-09482-0

42. Ricker, W.E. Growth Rates and Models. In Fish Physiology; Hoar, W.S., Randall, D.J., Brett, J.R., Eds.; Academic Press: New York, NY, USA, 1979; Volume 8, pp. 677–743.

43. Handisyde, N.T.; Ross, L.G.; Badjeck, M.-C.; Allison, E.H. *The Effects of Climate Change on World Aquaculture: A Global Perspective*; Department for International Development: London, UK, 2006.

44. Boyd, C.E.; Jescovitch, L.N. Penaeid Shrimp Aquaculture. In Fisheries and Aquaculture; Lovrich, G., Thiel, M., Eds.; The Natural History of the Crustacea; Oxford University Press: New York, NY, USA, 2020; Volume 9, pp. 233–258.

45. El-Waziry, I.A.K.; Eissa, A.E.; El-Tarabili, R.M.; Abouelhassan, E.M.; Ghetas, H.A.;, et al. Parasitic Crustaceans as a Potential Vector of MDR *Vibrio alginolyticus* Infection among Farmed Marine Fish in Some Earthen-Pond Based Egyptian Aquaculture Facilities: Molecular, Epidemiological, and Pathological Evidences. Parasitol. Int. 2025, 108, 103066. 10.1016/j.parint.2025.103066

46. Soliman, N.F.; Yacout, D.M.M. Aquaculture in Egypt: Status, Constraints and Potentials. Aquac. Int. 2016, 24, 1201–1227. 10.1007/s10499-016-9989-9

47. Fanchette, S. Delta Vulnerability Linked to Climate and Environmental Changes: Metropolization Challenges in Asian and Nile Deltas. In Middle Eastern Cities in a Time of Climate Crisis; Deboulet, A., Mansour, W., Eds.; CEDEJ–Égypte/Soudan: Cairo, Egypt, 2022; pp. 91–110. 10.4000/books.cedej.8574

48. Mounir, E. Egypt’s Nile Delta under Threat, Part 1: The Sea Engulfs Kafr El-Sheikh. Earth Journalism Network, 2023. Available online: https://earthjournalism.net/stories/egypts-nile-delta-under-threat-part-1-the-sea-engulfs-kafr-el-sheikh (accessed on 28 October 2024).

49. Mahmoud, N.E.; Fahmy, M.M.; Abuowarda, M.M.; Zaki, M.M.; Ismael, E.; Ismail, E.M. Influence of Water Quality on Isopod Infestation in Mediterranean Fish. *Int*. J. Vet. Sci. 2019, 8, 174–181.

50. Mahmoud, N.E.; Fahmy, M.M.; Abuowarda, M.M.; Zaki, M.M.; Ismail, E.M.; Ismael, E.S. Mediterranean Sea Fry; a Source of Isopod Infestation Problem in Egypt with Reference to the Effect of Salinity and Temperature on the Survival of *Livoneca redmanii* (Isopoda: Cymothoidae) Juvenile Stages. J. Egypt. Soc. Parasitol. 2019, 49, 235–242. 10.21608/jesp.2019.68309

51. Rajmohan, N.; Masoud, M.H.Z.; Niyazi, B.A.M. Impact of Evaporation on Groundwater Salinity in the Arid Coastal Aquifer, Western Saudi Arabia. Catena 2021, 196, 104864. 10.1016/j.catena.2020.104864

52. Do, D.D.; Le, A.H.; Vu, V.V.; Nguyen, D.P.T.; Can, H.V. Effects of Water Quality Parameters on Growth Performance of Intensive Shrimp Pond (*Litopenaeus vannamei*). J. Agric. Dev. 2024, 23, 155–169.

53. Patkaew, S.; Direkbusarakom, S.; Hirono, I.; Wuthisuthimethavee, S.; Powtongsook, S.; Pooljun, C. Effect of Supersaturated Dissolved Oxygen on Growth, Survival, and Immune-Related Gene Expression of Pacific White Shrimp (Litopenaeus vannamei). Vet. World 2024, 17, 50–58. 10.14202/vetworld.2024.50-58

54. Wetzel, R.G. Limnology: Lake and River Ecosystems, 3rd ed.; Academic Press: San Diego, CA, USA, 2001.

55. Osaka, K.; Yokoyama, R.; Ishibashi, T.; Goto, N. Effect of Dissolved Oxygen on Nitrogen and Phosphorus Fluxes from Lake Sediments and Their Thresholds Based on Incubation Using a Simple and Stable Dissolved Oxygen Control Method. Limnol. Oceanogr. Methods 2022, 20, 1– 14. 10.1002/lom3.10466

56. Ariadi, H.; Mahmudi, M.; Fadjar, M. Correlation between Density of *Vibrio* Bacteria with *Oscillatoria* sp. Abundance on Intensive Litopenaeus vannamei Shrimp Ponds. Res. J. Life Sci. 2019, 6, 114–129. 10.21776/ub.rjls.2019.006.02.5

57. Huang, F.; Pan, L.; Song, M.; Tian, C.; Gao, S. Microbiota Assemblages of Water, Sediment, and Intestine and Their Associations with Environmental Factors and Shrimp Physiological Health. Appl. Microbiol. Biotechnol. 2018, 102, 8585–8598. 10.1007/s00253-018-9229-5

58. Le, N.T.T.; Armstrong, C.W. Choice of Climate Risk Adaptive Measures in Shrimp Farming—A Case Study from the Mekong, Vietnam. Aquac. Econ. Manag. 2024, 28, 340–368. 10.1080/13657305.2023.2273483

